# A C-N-Water Model Predicts the Global Distribution of Biocrust Phototrophs

**DOI:** 10.64898/2026.12.20.775543

**Authors:** Shloka V Janapaty, Christopher P Kempes, Mingzhen Lu

## Abstract

Biocrusts—communities of soil phototrophs—may be responsible for a large portion of land nitrogen fixation. However, theoretical efforts have focused on symbiotic nitrogen fixation by vascular plants, whereas little attention has been given to biocrusts despite their ecological and evolutionary significance. We here ask a basic question: what resources determine where biocrust phototrophs dominate across biomes? We propose a carbon, nitrogen, and water-based model to predict the global distribution of cyanobacteria and mosses over long-term ecosystem development. Our approach differs from previous approaches in that we mechanistically resolve the coupling between the nitrogen cycle, water, and competition that together determine their global distributions. Despite the apparent complexity of these systems, our model predicts the dominant community type accurately (86%) at 274 field sites. We find that cyanobacteria dominate where wet days are few and evaporation rates are high, whereas in wetter climates, mosses replace them over decades of ecological succession. Nitrogen supply further constrains model outcomes. We then project these results to build a global map of biocrust phototrophs under present and future climate conditions. Our map suggests that mosses potentially dominate 57% of global land area and cyanobacteria 21%, largely concentrated in dry biomes. Under SSP2-4.5, climate change shifts 10% of land cells, largely toward earlier successional stages. These results provide Earth system models, built largely around vascular plants, with a starting point for improving their capability to model land surfaces. Most importantly, our work adds to the growing recognition that biocrusts are an overlooked component of global biogeochemistry.

## 1 Introduction

Global climate models traditionally resolve land biota into a few functional types, largely based on the characteristics of vascular plants (Haverd et al. 2018; Sulman et al. 2019; Wang et al. 2010; Zhu et al. 2019). This is an appropriate simplification when plants mediate a bulk flux, such as photosynthesis, but fails to accurately represent important fluxes that depend upon organismal strategy, such as nitrogen fixation (Peng et al. 2020). Because fixation is metabolically expensive (Broda & Peschek 1980; Gutschick 1981), it induces a tradeoff at the organism level between the allocation of carbon towards nitrogen versus other potentially advantageous metabolic activities. As a result, fixation is a costly strategy with critical competitive consequences.

The difficulty of representing fixation at the global scale has necessitated research into basic questions, such as which organisms contribute how much to the global nitrogen cycle (Davies-Barnard & Friedlingstein 2020; Lu & Hedin 2019; Reis Ely et al. 2025). A wide range of organisms perform fixation. Symbiotic nitrogen-fixing plants (e.g., legumes) exchange carbon with prokaryotes to acquire nitrogen. The vast majority of this type of fixation occurs in root nodules, structures inhabited by specific nitrogen-fixing bacteria such as rhizobia and Actinomycetota. However, nitrogen-fixing prokaryotes can also live independently (e.g., cyanobacteria) or within structures provided by nonvascular plants such as mosses (e.g., *Sphagnum*) (Adams & Duggan 2008). In fact, free-living nitrogen fixation is the oldest fixation strategy in the land biosphere, with terrestrial cyanobacteria likely appearing as early as the late Mesoproterozoic (1.3 to 1.0 bya) (Horodyski & Knauth 1994). We will henceforth refer to this community (free-living, nitrogen-fixing cyanobacteria, lichens, algae, and nonvascular plants, such as mosses) as biocrust phototrophs (Weber et al. 2022). For convenience, we extend the usage of this term to other biomes, such as boreal forests and tundra, where the same communities are not traditionally called biocrusts.

Recent studies suggest that biocrust phototrophs may, in fact, be responsible for a large portion of land nitrogen fixation (Davies-Barnard & Friedlingstein 2020; Elbert et al. 2012; but see Reis Ely et al. 2025 and forthcoming work by one of us, S.V.J., for problems with prior estimates). Yet theoretical efforts have overwhelmingly focused on vascular plants (Hedin et al. 2009; Menge et al. 2008; Rastetter et al. 2001; Vitousek & Field 1999), whereas little attention has been given to biocrust phototrophs despite their ecological and evolutionary significance.

We therefore ask a very basic question about these communities: what governs their global biogeographic distribution? We view the literature on this question as progressing along two largely separate lines that have not yet been unified. First, environmental niche models predict where these communities occur from statistical associations with climate and soil properties (Rodriguez-Caballero et al. 2018), but they do so without representing competition and resource constraints (e.g., light, water, nitrogen). Second, dryland ecologists who have long been interested in the resource dynamics that produce spatial patterns (Klausmeier 1999) increasingly include biocrust phototrophs as state variables, in order to pose questions about competition (Jia et al. 2019; Kinast et al. 2013), succession (Sun et al. 2025), and self-organization (ibid.). However, these models focus exclusively on water as the mechanism driving competition. A new approach is therefore needed to resolve the coupling between the nitrogen cycle, water, and competition that together determine the global biogeographic distribution of these communities.

We propose a carbon, nitrogen, and water-based model to predict the global distribution of biocrust phototrophs over long-term ecosystem development. Our approach is premised on the idea that these communities vary in their functional metabolic traits. Specifically, we consider two functional groups: cyanobacteria (*B*^0^), which can acquire limiting nitrogen from fixation, and mosses (*B*^1^), which lack fixation ability but are superior competitors for carbon. We selected these two groups because they minimally represent a widespread tradeoff across biocrust communities, and because both have broad biogeographic extent.

## 2 Model

Our model (Fig. 1) has three main features: (i) cyanobacteria (*B*^0^) and moss (*B*^1^) compete for limiting resources in the context of explicit soil carbon, nitrogen, and water pools, (ii) resources change in their long-term availability, and (iii) cyanobacteria can vary their nitrogen fixation rates in response to local environmental conditions. This structure recapitulates the resource-ratio hypothesis of ecological succession (Tilman 1985), but at the microscale ecologies that appear earliest in primary succession and in the assembly of the land biosphere.

**Figure 1:**
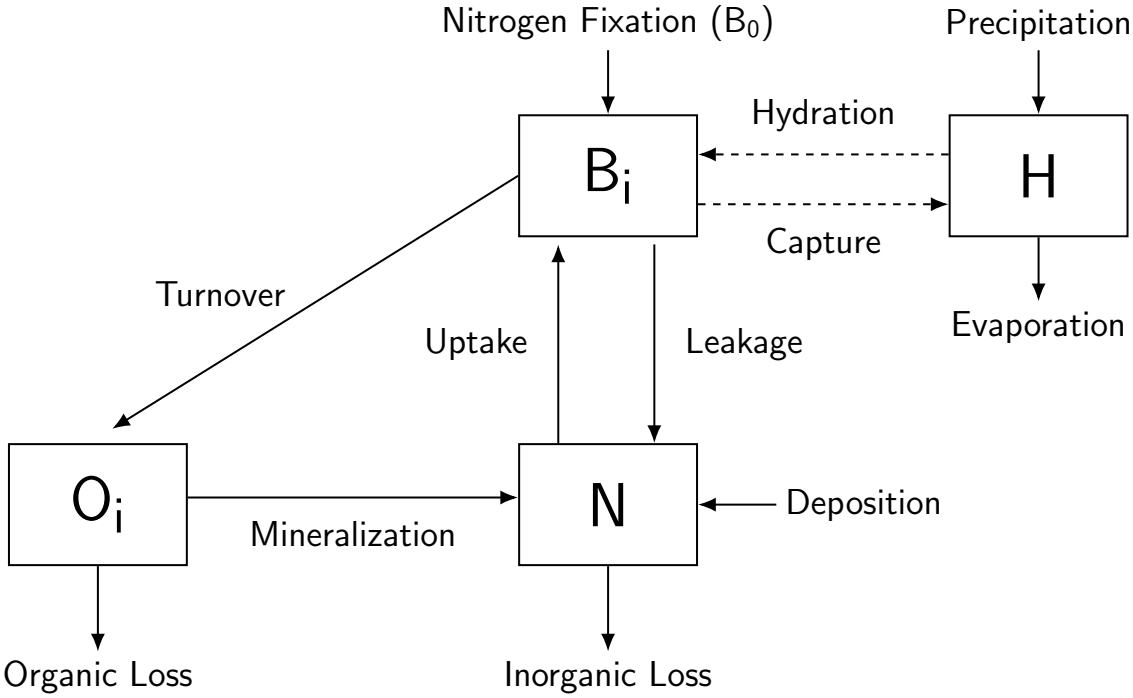
Model system (Equations 1–4). *B*^*i*^ represents the biomass of functional group *i, O*^*i*^ represents soil organic matter, *N* represents available soil nitrogen, and *H* represents a thin surface water layer. Solid arrows are fluxes between pools, whereas dashed arrows are interactions that affect the fluxes but are not themselves fluxes.

We describe the growth of cyanobacteria (*B*^0^) and moss (*B*^1^) biomass [g C m^*−*2^] within their resource environment (Equations 1–4). For the purposes of this model, the resource environment is a 1 m^2^ patch with soil organic matter *O*^*i*^ [g C m^*−*2^], available soil nitrogen *N* [g N m^*−*2^], and a thin layer of surface water *H* [g m^*−*2^]. For *i ∈ {*0, 1*}*,

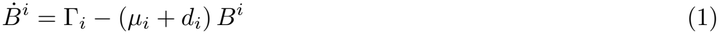

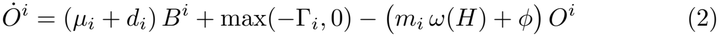

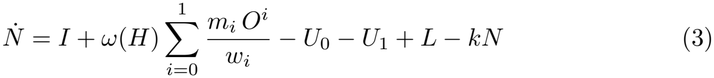

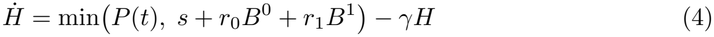

where 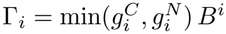 is the growth of functional group *i*, given by:

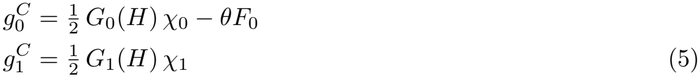

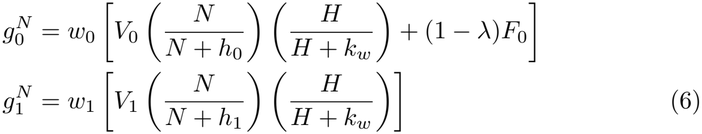

where *µ*_*i*_ is the natural rate of turnover, *d*_*i*_ is the disturbance rate, *m*_*i*_ is the maximum rate of mineralization for *i, ω*(*H*) is the dependence of mineralization on water availability, *ϕ* is the rate of hydrological leaching, *w*_*i*_ is the C:N ratio of *B*^*i*^, *G*_*i*_(*H*) is the photosynthesis rate of *B*^*i*^, *χ*_*i*_ is crowding for light and space, *h*_*i*_ is the nitrogen-dependent half-saturation constant for nitrogen uptake, and *k*_*w*_ is the water-dependent half-saturation constant for nitrogen uptake. Expressions for *ω*(*H*), *G*_*i*_(*H*), *χ*_*i*_, *F*_0_, and *U*_*i*_ are given in Appendix Section A.1.2, and parameter values are given in Appendix Table A.1.

In our model, available soil nitrogen increases through three processes: (i) atmospheric nitrogen deposition *I*, (ii) mineralization of organic matter *m*_*i*_, and (iii) leakage *L*, which is the leaked fraction *λF*_0_*B*^0^ plus excess fixed nitrogen. It decreases when *B*^*i*^ takes up soil nitrogen at the rate *U*_*i*_ and from inorganic loss *k*. Apart from deposition, fixation, leaching, and export, total soil nitrogen in the system is conserved.

Surface water increases with precipitation *P* (*t*) [g m^*−*2^ day^*−*1^], up to the infiltration capacity of bare soil *s* plus *r*_*i*_ per unit biomass of *i*, and evaporates at rate *γ*.

Growth of each group is limited by either carbon (via light and space) or nitrogen, following Liebig’s law of the minimum (de Baar 1994; Liebig 1840).

This allows us to encode major metabolic and physiological differences between the two groups. For example, a defining feature of cyanobacteria is their ability to fix nitrogen (*F*_0_). We therefore allow *B*^0^ to acquire nitrogen either through soil uptake or through facultative fixation (i.e., up- or down-regulating fixation in response to soil nitrogen availability; see Menge et al. 2009), at an explicit carbon cost *θ*. Both groups can take up available soil nitrogen according to their realized growth rates (Appendix Section A.1.2), constrained by a maximum rate of uptake *V*_*i*_. Because cyanobacteria and moss cannot regulate their internal water content (i.e., poikilohydry), all metabolic activity (e.g., photosynthesis, nitrogen uptake, fixation, mineralization) also depends on the availability of water.

## 3 Data and Simulation Methods

We then apply the dynamical equations for growth developed above (Equations 1–4) to the question of dominance, and ultimately, global biogeography.

First, we simulated stochastic precipitation such that each model run experiences a realistic sequence of wetting and drying events. We parametrically defined the surface water layer *H* to receive precipitation *P* (*t*) up to an infiltration capacity of *s* for bare soil plus *r*_*i*_ per unit biomass of functional group *i* (Equation 4). Retained water evaporates at rate *γ*. We specified water inputs by mean annual precipitation *ρ* and the number of wet days per year *n*. Together, these determine the frequency and mean intensity of precipitation events, with precipitation events drawn from a right-skewed distribution whose mean is *ρ/n*. Parameter values are given in Appendix Table A.1.

To evaluate the model globally, we needed to reduce climate to a small number of axes. While mean annual precipitation seemed a natural contender, we found that the outcome was less sensitive to the amount of rain than to its frequency and to how long biomass remains wet. We therefore hold precipitation at 500 mm year^*−*1^ across model runs as a reference value.

As a result, we characterized each 1^*°*^ land cell by two hydrological quantities: wet days per year (*n*) and evaporation rate (*γ*). The number of wet days per year (days with *≥* 1 mm of precipitation) was calculated from WeatherBench 2 ERA5 daily precipitation (1995–2014) (Hersbach et al. 2018; Rasp et al. 2024). The evaporation rate *γ* was derived from annual reference evapotranspiration in the Global Aridity Index and Potential Evapotranspiration Database v3.1 (Zomer et al. 2022; see Appendix Section A.2 for the derivation). We then evaluated the model over nearly the entire global distribution of these two quantities. For each point in this climate space, we ran six replicate runs of the model with random initial conditions and independent precipitation for 100 years. We then classified the results as bare soil, cyanobacteria (*B*^0^), moss (*B*^1^), coexistence (both species are present), or bistability (the outcome depends upon initial conditions). Please note that these states describe the community outcome on the timescale of a century rather than a true asymptotic equilibrium.

To validate the model, we compiled 274 field observations of biocrust phototroph communities from published studies (Appendix Table A.2). These observations are a subset of a forthcoming global database of nitrogen fixation by biocrusts (S.V.J., unpublished data). We classified each site by its dominant functional group, either cyanobacteria or moss, using the authors’ descriptions of the community. We then computed the sites’ *n* and *γ* values from the aforementioned data products. Notably, these field observations cannot distinguish coexistence from bistability, so we grouped these two predictions together when evaluating the model (Table 1).

**Table 1.** Model predictions versus field observations of biocrust phototrophs at *n* = 274 sites (Appendix Table A.2). Rows give the model’s predicted state at each site’s climate (nearest grid point after a simulation length of 100 years). Columns give the observed dominant community: cyanobacteria (*B*^0^) or moss (*B*^1^). “Coexistence” includes both coexistence and bistability because field observations cannot distinguish the two.

|  | Observed *B*<sup>0</sup> | Observed *B*<sup>1</sup> |
|---|---|---|
| *B*<sup>0</sup> | **0.76**<br>(*n* = 54) | **0.24**<br>(*n* = 17) |
| Coexistence | **0.31**<br>(*n* = 4) | **0.69**<br>(*n* = 9) |
| *B*<sup>1</sup> | **0.05**<br>(*n* = 9) | **0.95**<br>(*n* = 181) |

We then projected the model outcomes from climate space into geographic space in order to derive the potential global biogeographic distribution. For each land cell, we used the outcome of the simulated point closest to its *n* and *γ* values. Because the phase diagram only spanned 94% of land cell values, we performed additional simulations for the 6% of climates outside it (*n ≤* 5, *n >* 300, or *γ >* 3). Notably, in this analysis, we excluded cells north of 80^*°*^ N because the evapotranspiration data are not reliable there.

Finally, we projected the model’s predictions to 2041–2060 under the SSP2-4.5 climate scenario (O’Neill et al. 2016). To do this, we referenced five models from the CMIP6 multi-model ensemble (Eyring et al. 2016) (Appendix Table B.1). For changes in *n*, we used the daily precipitation values of NEX-GDDP-CMIP6 v2.0 (Thrasher et al. 2012, 2022, 2021), relative to 1995-2014. For changes in *γ*, we used the ratio of future to baseline potential evapotranspiration, calculated with the Hargreaves equation (Hargreaves & Samani 1985) from WorldClim 2.1 temperatures (Fick & Hijmans 2017). For these projections, nitrogen deposition was held at its default value of *I* = 0.001 g N m^*−*2^ day^*−*1^, which is the mean deposition rate across our 274 field sites (Ackerman et al. 2019; Ackerman et al. 2018).

## 4 Results

### 4.1 Model-Data Comparison

We first compiled a global dataset of 274 field observations from biocrust phototroph communities, of which 67 are dominated by cyanobacteria and 207 by moss (Fig. 2A; Appendix Table A.2). These observations come from globally distributed sites across a broad range of water and nitrogen conditions.

**Figure 2:**
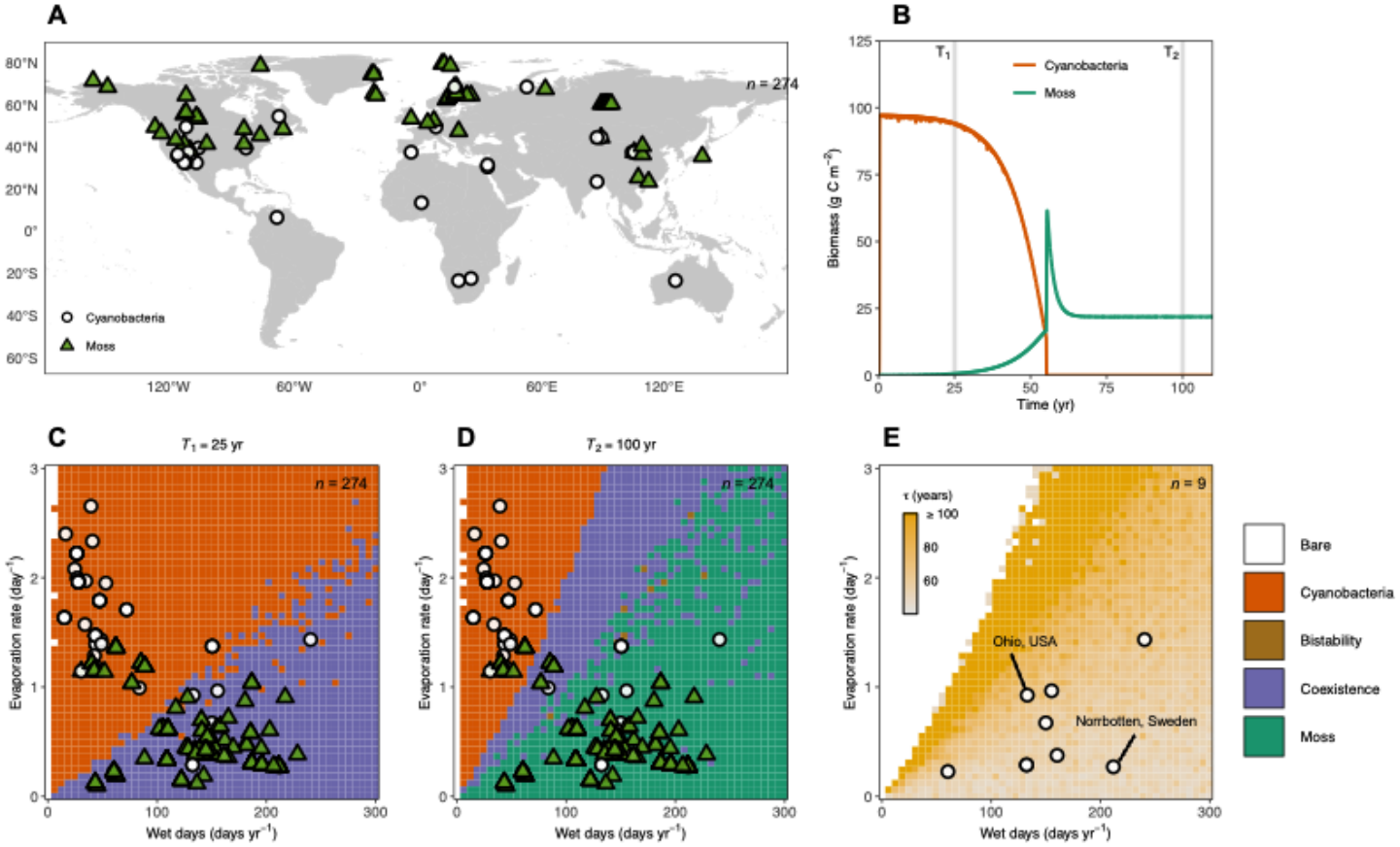
Model-Data Comparison. (A) Location of 274 field observations of biocrust phototroph communities from the literature (Appendix Table A.2; white circles = cyanobacteria; green triangles = moss). Each point contains at least one observation. Map lines delineate study areas and do not necessarily depict accepted national boundaries. (B) Successional dynamics from a single stochastic simulation at 200 wet days yr^*−*1^ and *γ* = 0.5 day^*−*1^. Orange represents cyanobacteria (*B*^0^) population and green represents moss (*B*^1^) population. We consider two time snapshots (in grey), *T*_1_ = 25 years, when cyanobacteria transiently dominate, and *T*_2_ = 100 years, after succession to moss. (C) Competitive outcomes predicted by the model at *T*_1_ = 25 years across wet days per year and evaporation rate (*γ*), with default global values for nitrogen deposition and mineralization (*I* = 0.001 g N m^*−*2^ day^*−*1^, *m*_0_ = 0.03 day^*−*1^). (D) Competitive outcomes predicted by the model at *T*_2_ = 100 years across wet days per year and evaporation rate (*γ*), with default global values for nitrogen deposition and mineralization (*I* = 0.001 g N m^*−*2^ day^*−*1^, *m*_0_ = 0.03 day^*−*1^). Colors correspond to *B*^0^, *B*^1^, coexistence (both species are present), bistability (outcome depends on initial conditions), and bare ground. The points show field observations as a function of the wet days per year and evaporation rate. In both (C) and (D), the icons correspond to field observations of the cyanobacterium *Microcoleus vaginatus* (top left) and the moss *Hylocomium splendens* (bottom right) from the dataset. (E) Time to succession (*τ*), the median from six runs over 100 years. Note that *τ* is defined only where moss (*B*^1^) establishes. The white circles (*n* = 9) mark cyanobacteria (*B*^0^) points that our model incorrectly predicted as moss (*B*^1^).

We then use our C-N-water model (Equations 1–4) to examine two major community outcomes via simulation: (i) cyanobacterial dominance and (ii) succession to moss. Figure 2B shows a single example run of our model over 100 years under frequent precipitation and slow evaporation (200 wet days yr^*−*1^ and *γ* = 0.5 day^*−*1^). The system initially approaches a cyanobacteria-dominated equilibrium and lingers near it for ~55 years until moss successfully invades. Here, succession follows the resource-ratio hypothesis (Tilman 1985), as cyanobacteria are superior competitors in a nitrogen-limited environment, but moss is a superior competitor for light and space (and, by extension, carbon).

In Fig. 2C and D, we consider the effect of several factors on model prediction. First, we ask how these two outcomes depend on hydrological conditions. To do this, we compress the environmental phase space of competitive outcomes into two hydrological parameters chosen for their salience to biocrust physiology: wet days per year (*n*) and evaporation rate (*γ*). Together, these parameters quantify the turnover time of the shallow water layer and thus the extent to which external water availability constrains growth.

We then evaluate the model predictions over nearly the entire global distribution of these two quantities (0–300 wet days yr^*−*1^, *γ* = 0–3 day^*−*1^). Bare cells only occur where precipitation is nearly absent (1 *≤ n ≤* 5 wet days yr^*−*1^). When wet days are low and evaporation rates are high, the model predicts cyanobacterial dominance (Fig. 2C and D). However, increasing the number of wet days or decreasing evaporation rates allows for coexistence (Fig. 2C and D) and eventually invasion by moss (Fig. 2D). Interestingly, bistability—in which the outcome depends on initial conditions—occurs in small, dispersed regions rather than in a single continuous region.

Second, we ask how the model predictions depend on timescale. From the perspective of stability, the long transient observed in Fig. 2B raises the question of whether a site that initially appears cyanobacteria-dominated will remain so over long-term ecosystem development. We find that 25 years of simulation length does not yield moss dominance under any hydrological parameter set (Fig. 2C). In contrast, at 100 years, moss can invade when wet days are high and evaporation rates are low (Fig. 2D). This feature of the system is of particular importance when comparing our model to data.

We next evaluate how our model performs against the global dataset (Table 1). We find that it classifies 90% of the points outside the coexistence band (*n* = 261) and 86% of all points (*n* = 274) correctly, with precisions of 0.76 and 0.95 for cyanobacteria and moss, respectively. The predicted band of coexistence and bistability also coincides with the region of the climate space where multiple cyanobacteria (*n* = 4) and moss (*n* = 9) observations co-occur.

The model makes two kinds of errors. One source of error comes from imperfect recall of cyanobacteria (0.81). Here, we consider one hypothesis consistent with our model. As the difference between Fig. 2C and D illustrates, misclassified sites may lie along the long transient towards moss dominance. Figure 2E shows the time to succession, *τ*, across climate space. We find that *τ* is highest along the cyanobacteria/moss boundary, but crucially, even interior points would require several decades without disturbance to reach a moss equilibrium (median = 62 years; minimum = 46 years). A second source of error is that 17 sites dominated by moss lie in climates where the model in fact predicts cyanobacteria. There are several possible explanations outside the scope of our model, including the possibility that these sites occupy wetter microsites, that they receive more than 500 mm of rain per year, or that symbiotic or associated organisms provide fixed nitrogen to moss.

### 4.2 Nitrogen Supply Constrains Model Outcomes

We next asked how the model predictions depend on local nutrient conditions. For the soil nitrogen cycle, we vary two fluxes that govern the supply of available soil nitrogen. The first is atmospheric deposition (*I*), which introduces new inorganic nitrogen into the system. The second is mineralization rate (*m*_0_), which converts soil organic nitrogen from cyanobacterial biomass into inorganic nitrogen available for uptake. Figure 3A and B show the phase diagrams at low deposition (*I* = 0.001 g N m^*−*2^ day^*−*1^) and high deposition (*I* = 0.01 g N m^*−*2^ day^*−*1^) rates. Similarly, Figure 3C and D show the environmental phase diagrams at low mineralization (*m*_0_ = 0.02 day^*−*1^) and high mineralization (*m*_0_ = 0.05 day^*−*1^) rates.

**Figure 3:**
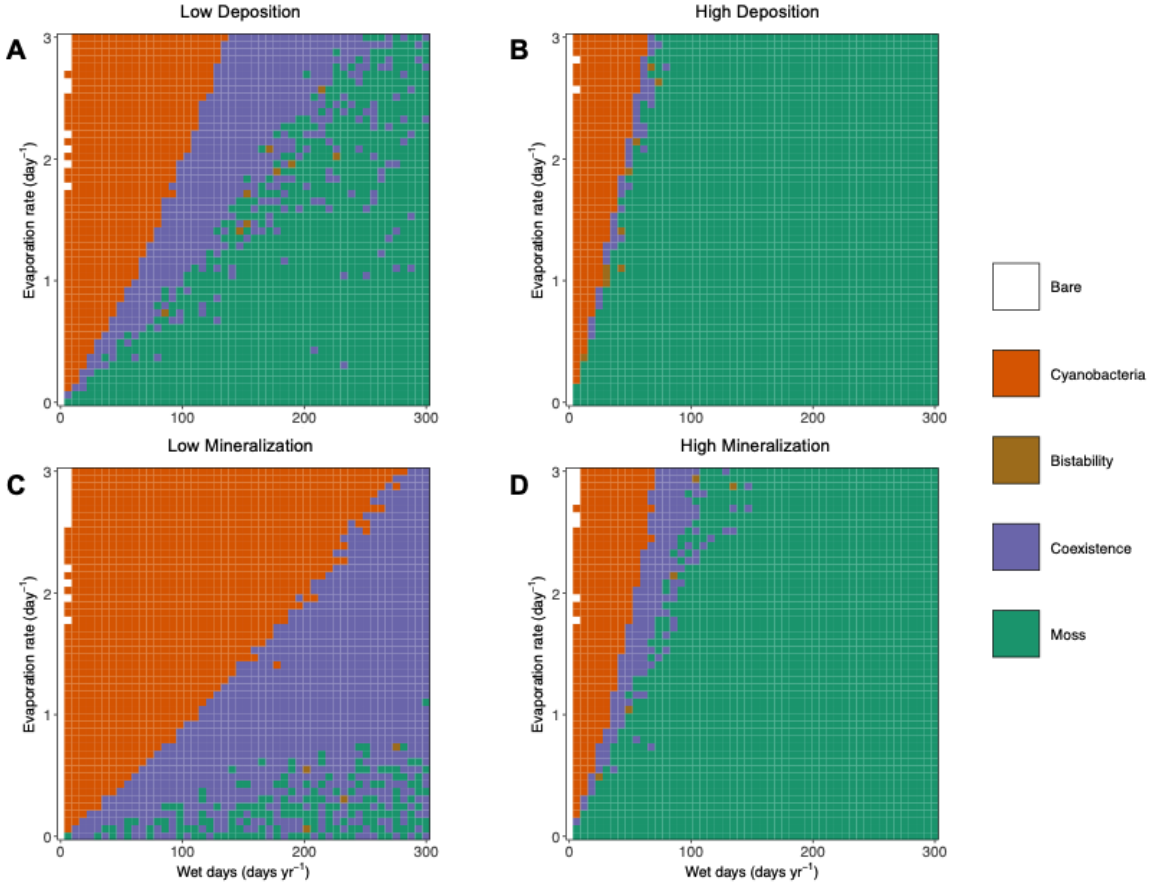
Competitive outcomes predicted by the model as a function of wet days per year and evaporation rate. (A-B) Outcomes at (A) a low nitrogen deposition rate (*I* = 0.001 g N m^*−*2^ day^*−*1^; the mean deposition rate across our field sites) and (B) a high nitrogen deposition rate (*I* = 0.01 g N m^*−*2^ day^*−*1^; comparable to a highly polluted dryland in southern China; Ackerman et al. 2019). For both (A) and (B), we hold *m*_0_ constant at 0.03 day^*−*1^. (C-D) Outcomes at (C) a low mineralization rate (*m*_0_ = 0.02 day^*−*1^) and (D) a high mineralization rate (*m*_0_ = 0.05 day^*−*1^). For both (C) and (D), we hold *I* constant at 0.001 g N m^*−*2^ day^*−*1^. Each cell shows the outcome after 100 years of simulation from six initial conditions. Colors correspond to *B*^0^, *B*^1^, coexistence (both species are present), bistability (outcome depends on initial conditions), and bare ground.

Nitrogen supply constrains whether moss can establish. Under every nitrogen condition, the moss region extends towards higher evaporation rates as the number of wet days rises, albeit at different slopes. When deposition is low (Fig. 3A), moss dominance is less widespread. Moss coexists with cyanobacteria across a substantial fraction of the climate space (24%) and is excluded entirely at the arid extreme of few wet days and high evaporation rates, where cyanobacteria dominate. When mineralization is low (Fig. 3C), this effect is even stronger. In contrast, both high deposition and high mineralization rates (Fig. 3B and D) allow moss to invade and dominate most of climate space (85% and 78%, respectively).

### 4.3 Global Biogeographic Distribution of Cyanobacteria and Moss

We next project the model into geographic space in order to obtain the entire global biogeographic distribution of cyanobacteria and moss. For simplicity, we do not include external factors such as vascular plants, snow, and ice, but these undoubtedly influence real distributions. For this reason, our global map should be interpreted as a potential biogeography.

To do this, we assign each 1^*°*^ grid cell the outcome of the 100-year simulation nearest to its number of wet days and evaporation rate. In Fig. 4A, we then compare this prediction to the literature observations in our dataset (Appendix Table A.2).

**Figure 4:**
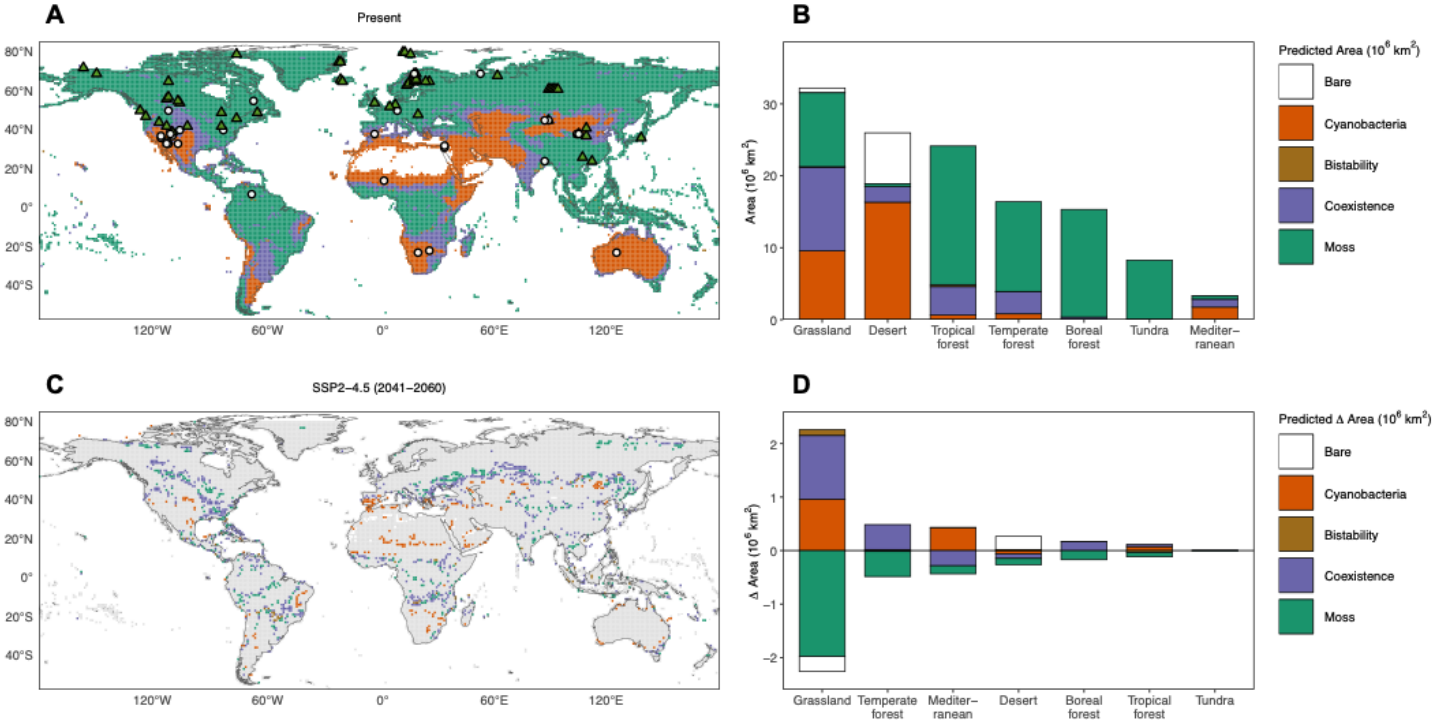
Potential global distribution of biocrust phototroph communities predicted by our model. (A) We predict the dominant species for each 1^*°*^ land cell as a function of its present-day wet days per year and evaporation rate at default nitrogen deposition and mineralization rates (*I* = 0.001 g N m^*−*2^ day^*−*1^, *m*_0_ = 0.03 day^*−*1^). As in Fig. 2 and Fig. 3, colors correspond to *B*^0^, *B*^1^, coexistence (both species are present), bistability (outcome depends on initial conditions), and bare ground. Cells in which some replicates end bare and others end with cyanobacterial dominance are shown as bare. Points show field observations, as in Fig. 2A (white circles = cyanobacteria; green triangles = moss). (B) Area of each biome under present climate. (C) Cells whose prediction changes under an SSP2-4.5 (2041–2060) climate scenario, colored by their future state. Unchanged cells are shown in grey. Future wet days were obtained by adding the five-model CMIP6 mean change to present-day values, and future evaporation rates by scaling present-day values by the five-model mean ratio of future to baseline potential evapotranspiration (Appendix Section B). (D) Change in the area of each biome under SSP2-4.5 (2041–2060) relative to (B). We plot the gains above zero and the losses below. Biomes follow RESOLVE Ecoregions 2017 (Dinerstein et al. 2017). We combine the three tropical and subtropical forest biomes, the two temperate forest biomes, and the tropical and temperate grassland, savanna, and shrubland biomes. Montane grasslands, flooded grasslands, and mangroves (5% of the area assigned to a biome) are not shown. Antarctica and land north of 80^*°*^ N are not shown (Methods). Map lines delineate study areas and do not necessarily depict accepted national boundaries.

Our results suggest that moss dominates the majority of global land area (57%; Fig. 4A), whereas cyanobacteria are less abundant (21%; Fig. 4A). Dividing the global map into biomes (Dinerstein et al. 2017) reveals that cyanobacterial dominance is confined almost entirely to deserts, where they dominate 63% of land area, grasslands (30%), and Mediterranean biomes (53%; Fig. 4B). Approximately 27% of desert area is predicted to remain bare, including hyperarid regions in the Sahara and Arabian Peninsula. In contrast, the model predicts that moss dominates more than 75% of land area in temperate forests, tropical forests, tundra, and boreal forests. Grasslands exhibit the largest fraction of coexistence and bistability (36%; Fig. 4B).

We then forecast the potential global map in 2041–2060 under the SSP2-4.5 climate scenario (O’Neill et al. 2016). By shifting wet day frequency and evaporation rate (Appendix Section B) under SSP2-4.5, we observed a change in community outcome in 10% of global cells (Fig. 4C). A substantial fraction of the shifts are from moss to coexistence or bistability (50%) and coexistence to cyanobacteria (12%), both of which reverse the successional trend. As such, the largest net changes are concentrated in grasslands, where wet days are few and evaporation rates are sufficiently high. Here, cyanobacteria gain 1.0 *×* 10^6^ km^2^ and moss loses 2.0 *×* 10^6^ km^2^ of land area (Fig. 4D).

## 5 Discussion

We developed a mechanistic model that predicts the global biogeographic distribution of biocrust phototrophs. Our approach fundamentally differs from environmental niche models (Rodriguez-Caballero et al. 2018) in that we predict community outcomes from the competitive consequences of fixation, a costly strategy, under resource constraints.

Despite the apparent complexity of these systems, and although we included no ecological features beyond carbon, nitrogen, and water, our model predicts the dominant community accurately (86%; Table 1). From the perspective of stability, we can be especially confident in predictions of cyanobacterial dominance because these outcomes do not depend on site history (Fig. 2E). One limitation of the model is that we treat moss as a non-fixer, whereas, in fact, many mosses host nitrogen-fixing partners (e.g., the *Sphagnum*–methanotroph symbiosis; Larmola et al. 2014). A moss with its own nitrogen supply could thus establish in climates where the model predicts cyanobacteria, or coexist with cyanobacteria over a wider region than the model predicts. This possibility may explain some model error.

We then produce a map of the global biogeographic distribution of biocrust phototrophs from dynamical equations. This map suggests that cyanobacteria dominate arid biomes, whereas moss dominates temperate, tropical, and boreal forests, as well as tundra. On aggregate, the global map predicts that moss also dominates the majority of global land area.

However, several assumptions affect how the global map should be interpreted. First, we held mean annual precipitation constant at 500 mm per year (Methods). Second, we did not represent other sources of competition (e.g., vascular plants) and as such, the map reflects a potential biogeographic distribution.

In projecting our results to 2041–2060, we find that on net, climate change under the SSP2-4.5 scenario pushes community outcomes towards earlier successional stages (Fig. 4C). This theoretical prediction is consistent with long-term field experiments on the Colorado Plateau, which found that experimental warming decreased moss abundance and favored cyanobacteria (Ferrenberg et al. 2015). However, the changes we predict are somewhat modest in area and most significant in grasslands (Fig. 4D).

Most importantly, our results suggest that both water and nitrogen are needed to predict the global biogeography of biocrust phototrophs. By virtue of their poikilohydry, both cyanobacteria and moss depend on water availability to perform their metabolic functions (Rajeev et al. 2013; Reed et al. 2012).

However, we find that hydrology is insufficient to predict succession (Fig. 3). In contrast, a model with nitrogen limitation alone predicts succession (Appendix Section C) but fails to distinguish cyanobacteria from moss outcomes across the climate space. These results lie at the juncture of dryland vegetation models (Jia et al. 2019; Kinast et al. 2013; Klausmeier 1999; Sun et al. 2025), which assume water to be the only limiting resource, and land models (Kou-Giesbrecht et al. 2021; Lawrence et al. 2019), which represent free-living fixation as a bulk flux, without competition. We therefore expect both our model and resulting global map to be useful starting points for higher-resolution studies and for representing biocrust phototrophs in land models.

## CRediT authorship contribution statement

**S.V.J**.: Conceptualization, Methodology, Software, Formal analysis, Investigation, Data curation, Visualization, Writing (original draft), Writing (review & editing). **C.P.K**.: Conceptualization, Visualization, Writing (review & editing). **M.L**.: Conceptualization, Methodology, Investigation, Visualization, Writing (review & editing).

## Data Availability

All data and code is archived at Zenodo (DOI: 10.5281/zenodo.25441660).

## Declaration of generative AI use

During the preparation of this work the author(s) used Claude to aid in the derive of *γ* for evapotranspiration. After using this tool/service, the author(s) reviewed and edited the content as needed and take(s) full responsibility for the content of the published article.

## Acknowledgments

We thank James Holehouse for conversations that greatly enriched this manuscript, Erwan Monier and Anna Chan for their contributions to the dataset, and members of the Lu Lab at New York University for their review of the manuscript.

S.V.J. was supported by the Santa Fe Institute Education Programs Scholarship Fund, a Lou Schuyler grant to James Holehouse from the Santa Fe Institute, an assistant research scientist position through grants to M.L. from NYU Arts & Science, and a National Science Foundation Graduate Research Fellowship [under Grant No. DGE-2444107]. S.V.J. and C.P.K. acknowledge support from National Science Foundation [Grant Award Number EF-2133863]. The funders had no role in study design, analysis, interpretation, writing, or the decision to submit. Any opinions, findings, and conclusions or recommendations expressed in this material are those of the author(s) and do not necessarily reflect the views of the National Science Foundation.

This study contains modified Copernicus Climate Change Service information (2026). Neither the European Commission nor ECMWF is responsible for any use that may be made of the Copernicus information or data it contains. Climate scenarios used were from the NEX-GDDP-CMIP6 dataset, prepared by the Climate Analytics Group and NASA Ames Research Center using the NASA Earth eXchange (NEX) and distributed by the NASA Center for Climate Simulation (NCCS). We acknowledge the World Climate Research Programme, which, through its Working Group on Coupled Modelling, coordinated and promoted CMIP6. We thank the climate modeling groups for producing and making available their model output, the Earth System Grid Federation (ESGF) for archiving the data and providing access, and the multiple funding agencies who support CMIP6 and ESGF.

## A Appendix

### A.1 C-N-Water Model

#### A.1.1. Parameters for C-N-Water Model

**Table A.1:** Parameter values for the C-N-water model (Equations 1–4). Unless stated otherwise, all simulations use these values. The number of wet days per year (*n*) and the evaporation rate (*γ*) define the climate space and are varied across simulations. We also varied *I* and *m*_0_ in Fig. 3.

| Parameter | Description | Units | Value |
|---|---|---|---|
| *μ*<sub>0</sub> | Turnover rate of cyanobacteria (*B*<sup>0</sup>) | day<sup>−1</sup> | 0.005 |
| *μ*<sub>1</sub> | Turnover rate of moss (*B*<sup>1</sup>) | day<sup>−1</sup> | 0.001 |
| *d*<sub>0</sub> | Disturbance mortality of cyanobacteria | day<sup>−1</sup> | 0.0001 |
| *d*<sub>1</sub> | Disturbance mortality of moss | day<sup>−1</sup> | 0.0005 |
| *K*<sub>0</sub> | Carrying capacity of cyanobacteria | g C m<sup>−2</sup> | 100 |
| *K*<sub>1</sub> | Carrying capacity of moss | g C m<sup>−2</sup> | 500 |
| *α*<sub>01</sub> | Competitive effect of moss on cyanobacteria | unitless | 5 |
| *α*<sub>10</sub> | Competitive effect of cyanobacteria on moss | unitless | 0.05 |
| *θ*<sub>*g*,0</sub> | Maximum photosynthesis rate, cyanobacteria | day<sup>−1</sup> | 0.5 |
| *θ*<sub>*g*,1</sub> | Maximum photosynthesis rate, moss | day<sup>−1</sup> | 0.1 |
| *k*<sub>*g*,0</sub> | Water half-saturation constant, cyanobacteria photosynthesis | g m<sup>−2</sup> | 100 |
| *k*<sub>*g*,1</sub> | Water half-saturation constant, moss photosynthesis | g m<sup>−2</sup> | 1000 |
| *w*<sub>0</sub> | C:N ratio of cyanobacteria | g C g<sup>−1</sup> N | 7 |
| *w*<sub>1</sub> | C:N ratio of moss | g C g<sup>−1</sup> N | 30 |
| *V*<sub>0</sub> | Maximum N uptake rate, cyanobacteria | g N g<sup>−1</sup> C day<sup>−1</sup> | 0.1 |
| *V*<sub>1</sub> | Maximum N uptake rate, moss | g N g<sup>−1</sup> C day<sup>−1</sup> | 0.1 |
| *h*<sub>0</sub> | N half-saturation constant, cyanobacteria uptake | g N m<sup>−2</sup> | 0.01 |
| *h*<sub>1</sub> | N half-saturation constant, moss uptake | g N m<sup>−2</sup> | 0.1 |
| *k*<sub>*w*</sub> | Water half-saturation constant, N uptake | g m<sup>−2</sup> | 100 |
| *f* | Maximum N fixation rate | g N g<sup>−1</sup> C day<sup>−1</sup> | 0.05 |
| *k*<sub>*f*</sub> | Water half-saturation constant, N fixation | g m<sup>−2</sup> | 500 |
| *θ* | Carbon cost of N fixation | g C g<sup>−1</sup> N | 5 |
| *λ* | Fraction of fixed N leaked to the soil | unitless | 0.3 |
| *m*<sub>0</sub> | Maximum mineralization rate, cyanobacterial organic matter | day<sup>−1</sup> | 0.03 |
| *m*<sub>1</sub> | Maximum mineralization rate, moss organic matter | day<sup>−1</sup> | 0.001 |
| *k*<sub>*ω*</sub> | Water half-saturation constant, mineralization | g m<sup>−2</sup> | 100 |
| *ϕ* | Leaching rate of soil organic matter | day<sup>−1</sup> | 0.01 |
| *I* | Atmospheric N deposition rate | g N m<sup>−2</sup> day<sup>−1</sup> | 0.001 |
| *k* | Loss rate of available soil N | day<sup>−1</sup> | 0.01 |
| *s* | Infiltration capacity of bare soil | g m<sup>−2</sup> day<sup>−1</sup> | 3000 |
| *r*<sub>0</sub> | Added infiltration capacity per unit biomass, cyanobacteria | g g<sup>−1</sup> C day<sup>−1</sup> | 10 |
| *r*<sub>1</sub> | Added infiltration capacity per unit biomass, moss | g g<sup>−1</sup> C day<sup>−1</sup> | 30 |
| *ρ* | Mean annual precipitation | mm year<sup>−1</sup> | 500 |
| *n* | Wet days per year | day yr<sup>−1</sup> | varied (0–300; up to 361 for the global map) |
| *γ* | Evaporation rate | day<sup>−1</sup> | varied (0–3; up to 3.9 for the global map) |

#### A.1.2 Realized growth rates and nitrogen uptake

The realized growth rate of *B*^*i*^ is the minimum of carbon and nitrogen-limited growth rates (Equations 5–6),

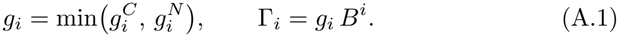

Carbon-limited growth depends on water availability, through its effect on photosynthesis *G*_*i*_(*H*), and *χ*_*i*_, which represents competition for light and space:

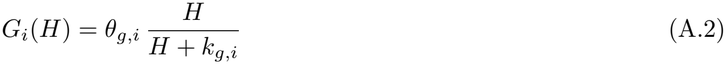

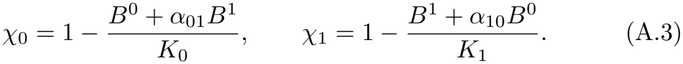

Because nitrogen fixation is energetically expensive, cyanobacteria only perform fixation if soil uptake is insufficient to meet their nitrogen demand (i.e., facultative fixation). Fixation rate *F*_0_ also depends on water availability:

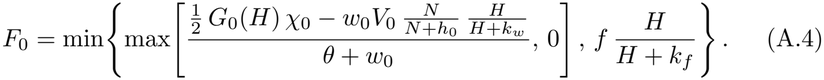

*B*^*i*^ only take up the available soil nitrogen necessary to support their growth (i.e., realized growth rate), as a function of their C:N ratio *w*_*i*_.

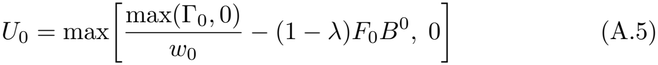

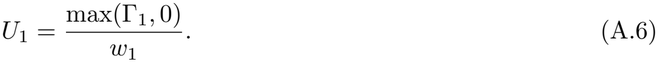

When growth is negative, the uptake of available soil nitrogen becomes zero. Like photosynthesis and fixation, mineralization rate also depends on water, given by *ω*(*H*) = *H/*(*H* + *k*_*ω*_).

### A.2 Deriving the evaporation rate from evapotranspiration

We derived the evaporation rate *γ* [day^*−*1^] from annual reference evapotranspiration *ET*_0_ [mm year^*−*1^] using the FAO-56 Penman–Monteith (Allen et al. 1998) estimates of *ET*_0_ for 1970–2000 from the Global Aridity Index and Potential Evapotranspiration Database v3.1 (Zomer et al. 2022).

In the absence of rain, *H* (Equation 4) loses water to evaporation, given by:

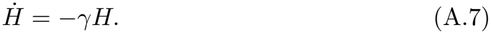

We assume that bare soil’s highest daily capacity is given by *H*_*s*_ = *s ×* 1 day = 3000 g m^*−*2^, which is equivalent to a water depth of 3 mm. For the global map, we capped *ET*_0_ at 4000 mm year^*−*1^ because it produced implausible outliers (0.03% of land pixels).

Because 1 mm of water is equivalent to 1000 g m^*−*2^, *H* = *H*_*s*_ yields:

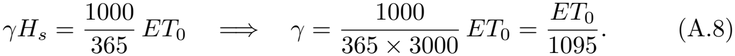

We can then take the reciprocal 1*/γ* to obtain the characteristic time over which bare soil dries.

#### A.3 Field observations used for model validation

**Table A.2:**
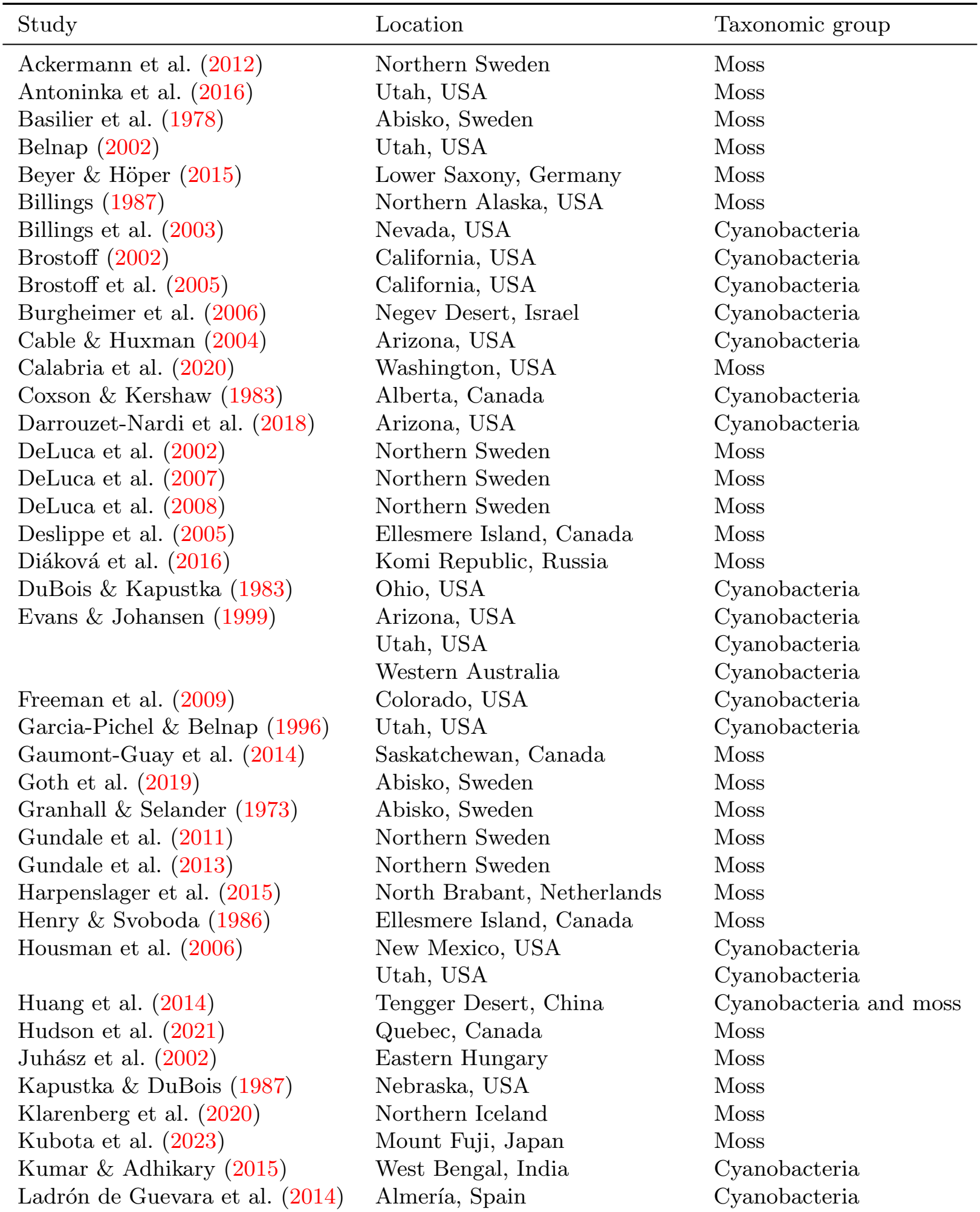
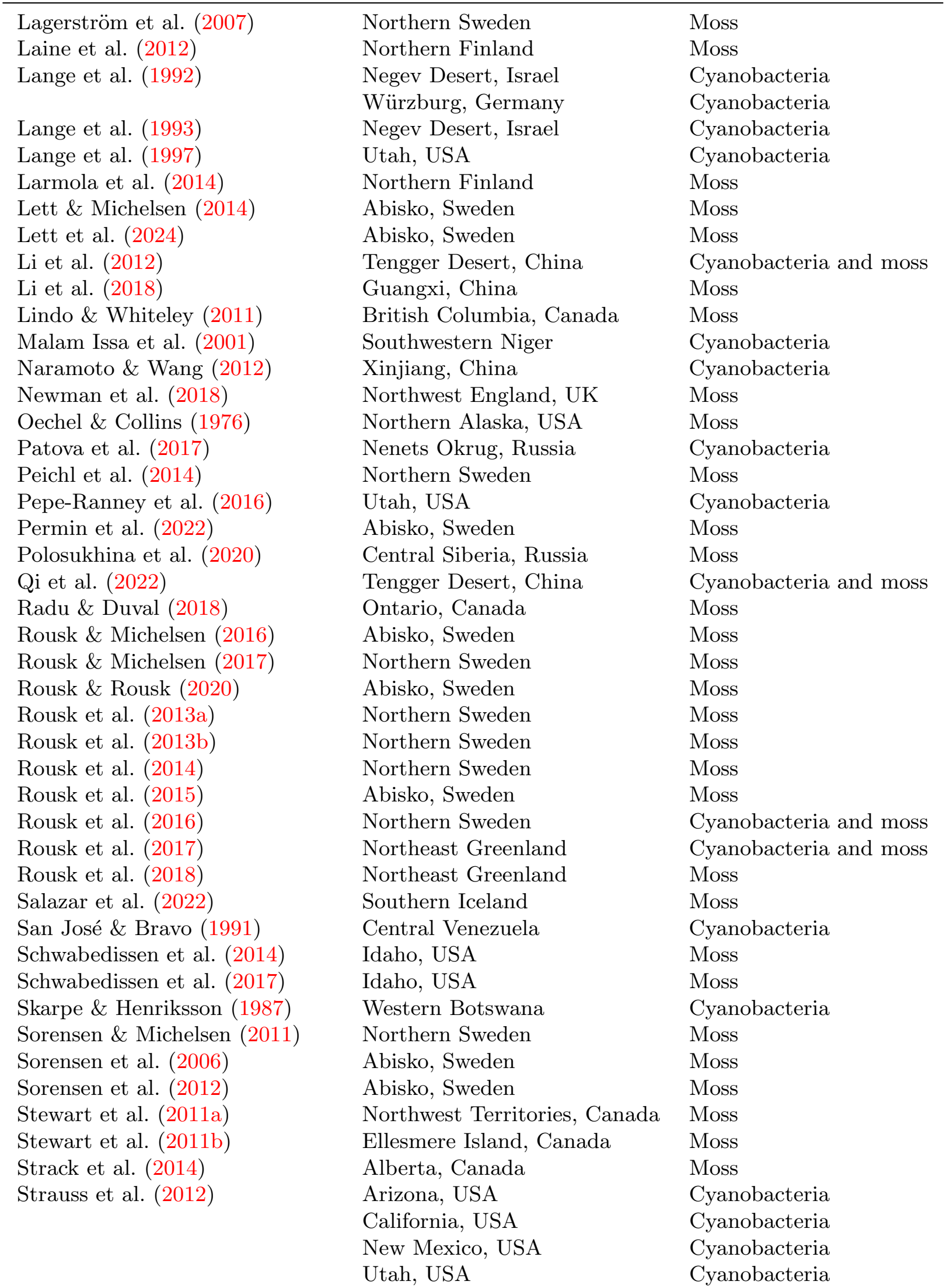
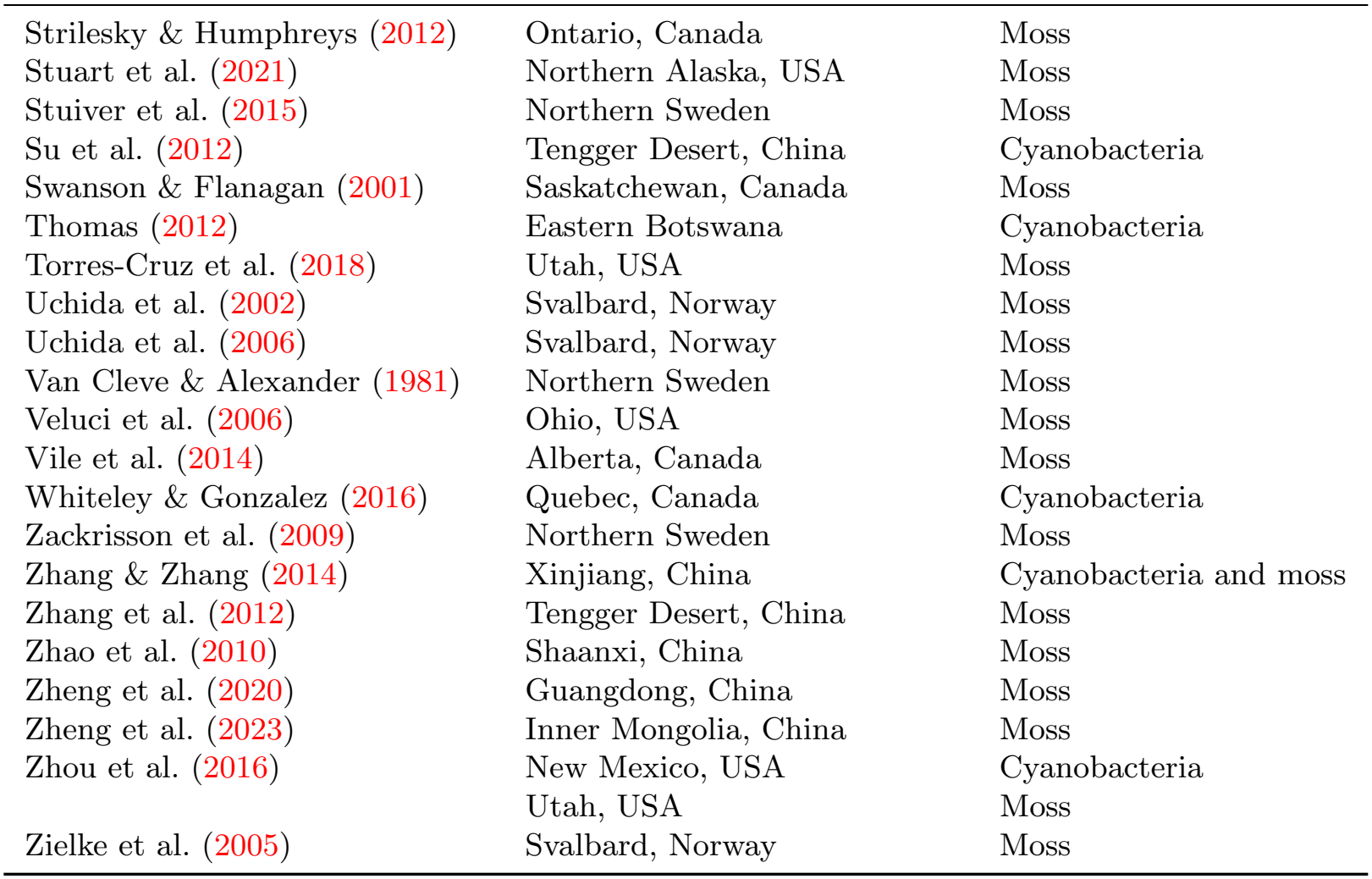
Dataset collected from the literature that was used to validate our model. Studies that contribute more than one location have multiple rows.

| Study | Location | Taxonomic group |
|---|---|---|
| Ackermann et al. (2012) | Northern Sweden | Moss |
| Antoninka et al. (2016) | Utah, USA | Moss |
| Basilier et al. (1978) | Abisko, Sweden | Moss |
| Belnap (2002) | Utah, USA | Moss |
| Beyer & Höper (2015) | Lower Saxony, Germany | Moss |
| Billings (1987) | Northern Alaska, USA | Moss |
| Billings et al. (2003) | Nevada, USA | Cyanobacteria |
| Brostoff (2002) | California, USA | Cyanobacteria |
| Brostoff et al. (2005) | California, USA | Cyanobacteria |
| Burgheimer et al. (2006) | Negev Desert, Israel | Cyanobacteria |
| Cable & Huxman (2004) | Arizona, USA | Cyanobacteria |
| Calabria et al. (2020) | Washington, USA | Moss |
| Coxson & Kershaw (1983) | Alberta, Canada | Cyanobacteria |
| Darrouzet-Nardi et al. (2018) | Arizona, USA | Cyanobacteria |
| DeLuca et al. (2002) | Northern Sweden | Moss |
| DeLuca et al. (2007) | Northern Sweden | Moss |
| DeLuca et al. (2008) | Northern Sweden | Moss |
| Deslippe et al. (2005) | Ellesmere Island, Canada | Moss |
| Diáková et al. (2016) | Komi Republic, Russia | Moss |
| DuBois & Kapustka (1983) | Ohio, USA | Cyanobacteria |
| Evans & Johansen (1999) | Arizona, USA | Cyanobacteria |
|  | Utah, USA | Cyanobacteria |
|  | Western Australia | Cyanobacteria |
| Freeman et al. (2009) | Colorado, USA | Cyanobacteria |
| Garcia-Pichel & Belnap (1996) | Utah, USA | Cyanobacteria |
| Gaumont-Guay et al. (2014) | Saskatchewan, Canada | Moss |
| Goth et al. (2019) | Abisko, Sweden | Moss |
| Granhall & Selander (1973) | Abisko, Sweden | Moss |
| Gundale et al. (2011) | Northern Sweden | Moss |
| Gundale et al. (2013) | Northern Sweden | Moss |
| Harpenslager et al. (2015) | North Brabant, Netherlands | Moss |
| Henry & Svoboda (1986) | Ellesmere Island, Canada | Moss |
| Housman et al. (2006) | New Mexico, USA | Cyanobacteria |
|  | Utah, USA | Cyanobacteria |
| Huang et al. (2014) | Tengger Desert, China | Cyanobacteria and moss |
| Hudson et al. (2021) | Quebec, Canada | Moss |
| Juhász et al. (2002) | Eastern Hungary | Moss |
| Kapustka & DuBois (1987) | Nebraska, USA | Moss |
| Klarenberg et al. (2020) | Northern Iceland | Moss |
| Kubota et al. (2023) | Mount Fuji, Japan | Moss |
| Kumar & Adhikary (2015) | West Bengal, India | Cyanobacteria |
| Ladrón de Guevara et al. (2014) | Almería, Spain | Cyanobacteria |
| Lagerström et al. (2007) | Northern Sweden | Moss |
| Laine et al. (2012) | Northern Finland | Moss |
| Lange et al. (1992) | Negev Desert, Israel | Cyanobacteria |
|  | Würzburg, Germany | Cyanobacteria |
| Lange et al. (1993) | Negev Desert, Israel | Cyanobacteria |
| Lange et al. (1997) | Utah, USA | Cyanobacteria |
| Larmola et al. (2014) | Northern Finland | Moss |
| Lett & Michelsen (2014) | Abisko, Sweden | Moss |
| Lett et al. (2024) | Abisko, Sweden | Moss |
| Li et al. (2012) | Tengger Desert, China | Cyanobacteria and moss |
| Li et al. (2018) | Guangxi, China | Moss |
| Lindo & Whiteley (2011) | British Columbia, Canada | Moss |
| Malam Issa et al. (2001) | Southwestern Niger | Cyanobacteria |
| Naramoto & Wang (2012) | Xinjiang, China | Cyanobacteria |
| Newman et al. (2018) | Northwest England, UK | Moss |
| Oechel & Collins (1976) | Northern Alaska, USA | Moss |
| Patova et al. (2017) | Nenets Okrug, Russia | Cyanobacteria |
| Peichl et al. (2014) | Northern Sweden | Moss |
| Pepe-Ranney et al. (2016) | Utah, USA | Cyanobacteria |
| Permin et al. (2022) | Abisko, Sweden | Moss |
| Polosukhina et al. (2020) | Central Siberia, Russia | Moss |
| Qi et al. (2022) | Tengger Desert, China | Cyanobacteria and moss |
| Radu & Duval (2018) | Ontario, Canada | Moss |
| Rousk & Michelsen (2016) | Abisko, Sweden | Moss |
| Rousk & Michelsen (2017) | Northern Sweden | Moss |
| Rousk & Rousk (2020) | Abisko, Sweden | Moss |
| Rousk et al. (2013a) | Northern Sweden | Moss |
| Rousk et al. (2013b) | Northern Sweden | Moss |
| Rousk et al. (2014) | Northern Sweden | Moss |
| Rousk et al. (2015) | Abisko, Sweden | Moss |
| Rousk et al. (2016) | Northern Sweden | Cyanobacteria and moss |
| Rousk et al. (2017) | Northeast Greenland | Cyanobacteria and moss |
| Rousk et al. (2018) | Northeast Greenland | Moss |
| Salazar et al. (2022) | Southern Iceland | Moss |
| San José & Bravo (1991) | Central Venezuela | Cyanobacteria |
| Schwabedissen et al. (2014) | Idaho, USA | Moss |
| Schwabedissen et al. (2017) | Idaho, USA | Moss |
| Skarpe & Henriksson (1987) | Western Botswana | Cyanobacteria |
| Sorensen & Michelsen (2011) | Northern Sweden | Moss |
| Sorensen et al. (2006) | Abisko, Sweden | Moss |
| Sorensen et al. (2012) | Abisko, Sweden | Moss |
| Stewart et al. (2011a) | Northwest Territories, Canada | Moss |
| Stewart et al. (2011b) | Ellesmere Island, Canada | Moss |
| Strack et al. (2014) | Alberta, Canada | Moss |
| Strauss et al. (2012) | Arizona, USA | Cyanobacteria |
|  | California, USA | Cyanobacteria |
|  | New Mexico, USA | Cyanobacteria |
|  | Utah, USA | Cyanobacteria |
| Strilesky & Humphreys (2012) | Ontario, Canada | Moss |
| Stuart et al. (2021) | Northern Alaska, USA | Moss |
| Stuiver et al. (2015) | Northern Sweden | Moss |
| Su et al. (2012) | Tengger Desert, China | Cyanobacteria |
| Swanson & Flanagan (2001) | Saskatchewan, Canada | Moss |
| Thomas (2012) | Eastern Botswana | Cyanobacteria |
| Torres-Cruz et al. (2018) | Utah, USA | Moss |
| Uchida et al. (2002) | Svalbard, Norway | Moss |
| Uchida et al. (2006) | Svalbard, Norway | Moss |
| Van Cleve & Alexander (1981) | Northern Sweden | Moss |
| Veluci et al. (2006) | Ohio, USA | Moss |
| Vile et al. (2014) | Alberta, Canada | Moss |
| Whiteley & Gonzalez (2016) | Quebec, Canada | Cyanobacteria |
| Zackrisson et al. (2009) | Northern Sweden | Moss |
| Zhang & Zhang (2014) | Xinjiang, China | Cyanobacteria and moss |
| Zhang et al. (2012) | Tengger Desert, China | Moss |
| Zhao et al. (2010) | Shaanxi, China | Moss |
| Zheng et al. (2020) | Guangdong, China | Moss |
| Zheng et al. (2023) | Inner Mongolia, China | Moss |
| Zhou et al. (2016) | New Mexico, USA | Cyanobacteria |
|  | Utah, USA | Moss |
| Zielke et al. (2005) | Svalbard, Norway | Moss |

## B CMIP6 Models

**Table B.1:** Five CMIP6 models used to project wet days and evaporation rate for 2041-2060 under SSP2-4.5. Model names are given as CMIP6 source IDs.

| Model | Institution | Member | Grid | Reference |
|---|---|---|---|---|
| IPSL-CM6A-LR | Institut Pierre-Simon Laplace, France (IPSL) | r1i1p1f1 | 144 × 143 | Boucher et al. 2020 |
| MIROC6 | JAMSTEC, AORI, NIES, and R-CCS, Japan (MIROC) | r1i1p1f1 | 256 × 128 | Tatebe et al. 2019 |
| MPI-ESM1-2-HR | Max Planck Institute for Meteorology, Germany (MPI-M) | r1i1p1f1 | 384 × 192 | Müller et al. 2018 |
| MRI-ESM2-0 | Meteorological Research Institute, Japan (MRI) | r1i1p1f1 | 320 × 160 | Yukimoto et al. 2019 |
| UKESM1-0-LL | Met Office Hadley Cen-tre, UK (MOHC) | r1i1p1f2 | 192 × 144 | Sellar et al. 2019 |

## C Nitrogen-only model

### C.1 Parameters

**Table C.1:**
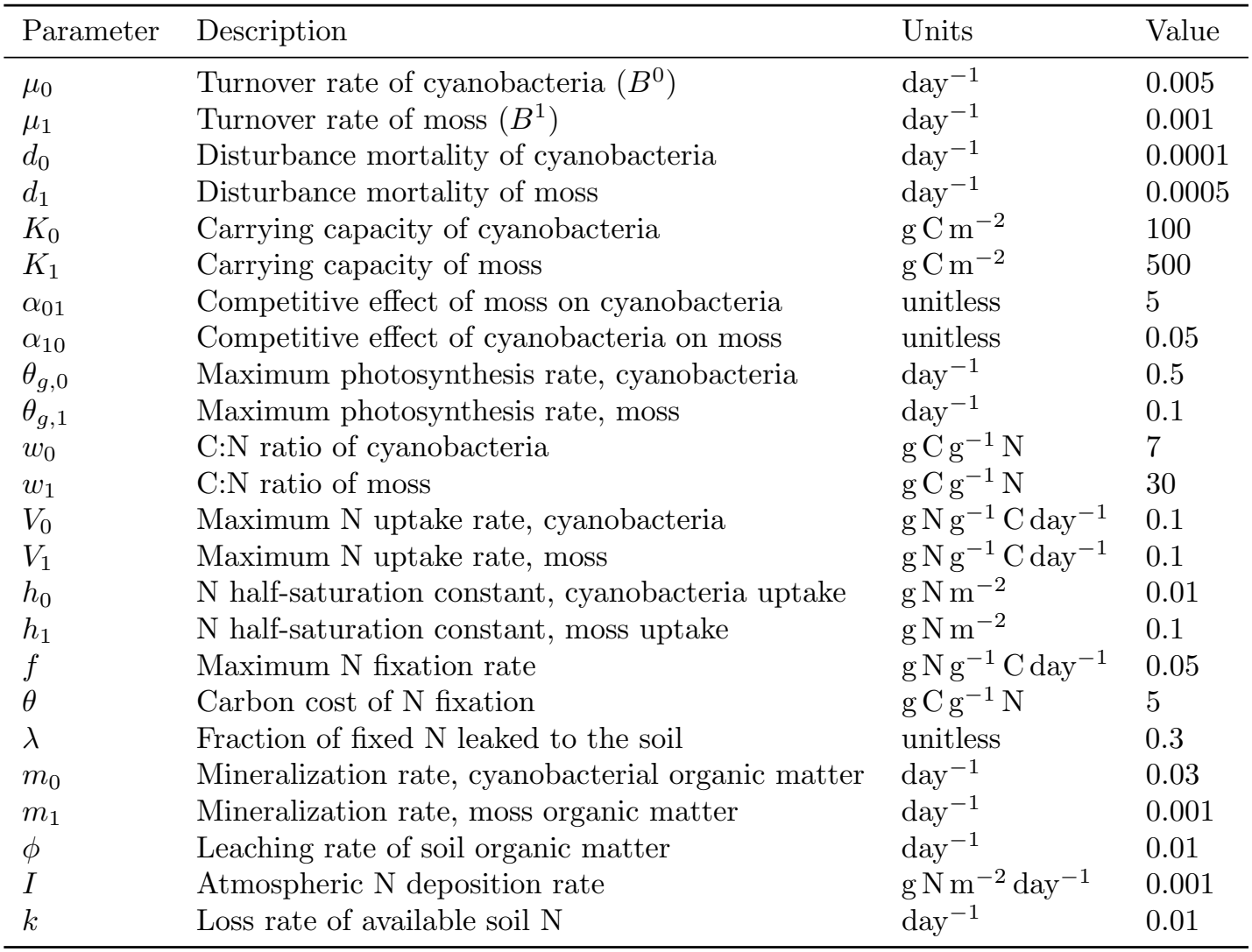
Parameter values for the nitrogen-only model (Equations C.1–C.3). All values are the same as in the C-N-water model (Appendix Table A.1).

### C.2 Model equations

We initially built our model without water in order to determine how important water limitation is in this system. These equations have the same underlying structure as our main model equations, but they simply assume water is never limiting. As a result, there is no surface water layer *H* and every rate that depends on water (photosynthesis, fixation, mineralization) is at its maximum value.

For *i* ∈ {0, 1},

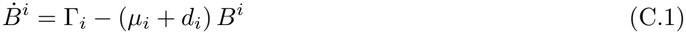

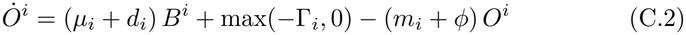

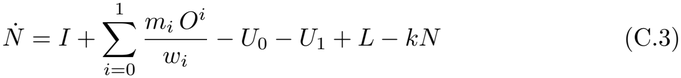

where 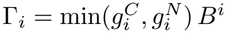 is the growth of functional group *i*, given by:

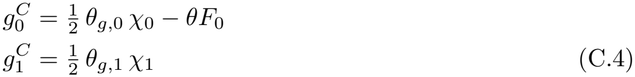

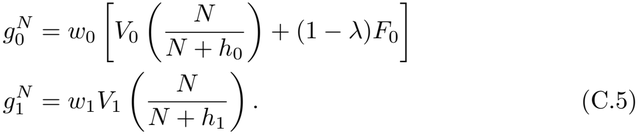

As in the C-N-Water model, *χ*_*i*_ represents competition for light and space:

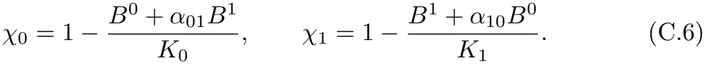

Because nitrogen fixation is energetically expensive, cyanobacteria only perform fixation if soil uptake is insufficient to meet their nitrogen demand (i.e., facultative fixation), up to a maximum rate *f* :

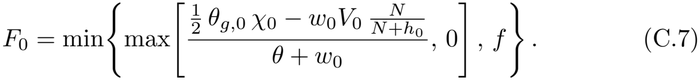

Nitrogen uptake *U*_*i*_ and leakage *L* are given by

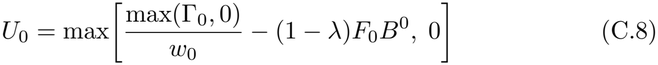

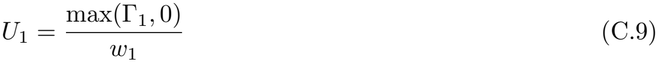

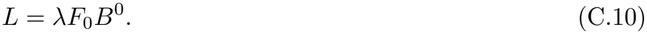

